# Haplotype-resolved single-cell analysis of X-chromosome inactivation in female PBMCs across adulthood

**DOI:** 10.64898/2026.12.01.770483

**Authors:** Lopamudra Dey

## Abstract

X-chromosome inactivation (XCI) silences one X chromosome in each female cell, producing a mosaic of cells expressing either the maternal or paternal X. In blood, this balance can become skewed with age, but how XCI patterns are distributed across immune cell types remains poorly characterized. Single-cell RNA sequencing (scRNA-seq) offers an opportunity to measure XCI directly at haplotype resolution, but practical workflows for public PBMC datasets remain limited. Here, we developed a haplotype-resolved workflow to quantify allele-specific expression of X-linked genes in 10x Genomics scRNA-seq data without parental genotypes. Reads were aligned with Cell Ranger, heterozygous chromosome X SNPs were identified with *bcftools*, SNPs were phased using a cell-aware approach based on allele co-occurrence across single cells, and haplotype-assigned UMIs were linked to cell types annotated with SingleR. We applied the workflow to PBMCs from four healthy female donors (28–59 years), identifying 73–486 informative phased X-linked SNPs per donor. Overall haplotype representation was close to balanced in the three high-depth donors aged 28–45 years (major haplotype fraction 0.52–0.53), whereas higher imbalance (0.59–0.60) was observed in donors older than 50 years, including an additional donor sampled during COVID-19. Genes subject to XCI, such as *PRRG3*, showed a strong and consistent haplotype bias across T cells, NK cells, monocytes, and B cells within each high-depth donor, whereas the pseudoautosomal escape genes *CD99* and *P2RY8* showed predominantly balanced biallelic expression, supporting the validity of the approach. These results demonstrate that haplotype-resolved XCI patterns can be recovered from standard PBMC scRNA-seq data and suggest that XCI bias in blood is shared across immune lineages. Larger cohorts will be needed to establish how XCI patterns change with age and disease.

## 1 Introduction

X-chromosome inactivation (XCI) is the epigenetic process by which one of the two X chromosomes in each female mammalian cell is transcriptionally silenced, achieving dosage compensation of X-linked genes between females and males [1]. XCI is established early in development, when the choice of which parental X chromosome to inactivate is made largely at random in each cell and is then stably inherited by its descendants. As a result, female tissues are mosaics of cells expressing either the maternal or the paternal X chromosome. XCI is, however, incomplete: an estimated 15–25% of human X-linked genes escape silencing to some degree, including genes in the pseudoautosomal regions (PARs), and escape can vary between individuals, tissues, and cell types [2, 3, 4].

Although the initial choice is random, the ratio of cells expressing each parental X chromosome can deviate substantially from 50:50, a phenomenon known as skewed XCI. In blood, the frequency of skewed XCI increases markedly with age [5, 6]. This age-associated skewing has been attributed to stochastic loss of hematopoietic stem cells, selection favoring cells carrying one X chromosome, and clonal expansion of hematopoietic progenitors, processes that overlap with age-related clonal hematopoiesis [7]. Because several X-linked genes have key roles in immune function, and some escape XCI in immune cells [8, 9], changes in XCI patterns with age may contribute to sex differences in immune aging and in susceptibility to autoimmune disease.

Most studies of XCI skewing have relied on bulk assays, such as methylation-based analysis of the androgen receptor (*AR*) locus, which provide a single skewing estimate per sample and cannot resolve differences between cell types. Single-cell RNA sequencing (scRNA-seq) with allele-specific analysis offers a way to observe which X chromosome is active directly, at the level of individual genes and cells [10]. Large numbers of peripheral blood mononuclear cell (PBMC) scRNA-seq datasets generated with droplet-based platforms are now publicly available [11], but these data are sparse, strongly biased toward transcript ends, and rarely accompanied by genotype data, which makes haplotype-resolved analysis of XCI challenging. The study [12] investigated age-associated X-chromosome inactivation (XCI) escape using single-nucleus RNA sequencing (snRNA-seq). Allele-specific expression analysis using a Mus musculus–Mus castaneus mouse model enabled the identification of genes expressed from the inactive X chromosome. The findings demonstrated increased XCI escape with aging in specific hippocampal cell populations, highlighting age-dependent changes in X-linked gene expression. Recently developed tools such as FemXpress [13] have shown that cells in female scRNA-seq samples can be assigned to their inactive-X origin using X-linked SNPs detected in expressed reads, without parental genotype data. However, how XCI patterns vary across immune cell types and between individuals of different ages in healthy human PBMCs remains poorly characterized.

Here, I address this by combining variant calling directly from scRNA-seq reads with cell-aware haplotype phasing. Heterozygous single-nucleotide polymorphisms (SNPs) on chromosome X are identified with *bcftools* [14] and phased by exploiting XCI itself: because each cell expresses X-linked alleles predominantly from one active X chromosome, alleles of SNPs on the same parental X are co-detected in the same cells, allowing them to be assigned to a common haplotype without parental genotype data. Unique molecular identifiers (UMIs) overlapping phased SNPs are then assigned to haplotypes and aggregated across cells, genes, and cell types. Genes known to escape XCI serve as internal controls, since they are expected to show balanced expression from both haplotypes. The pipeline is publicly available at https://github.com/LopamudraDey/X-inactivation.

The objective of this study was to develop and apply this haplotype-resolved workflow to female PBMC scRNA-seq data in order to (i) quantify the degree of XCI skewing in individual donors, (ii) assess whether haplotype bias is consistent across immune cell types within a donor, (iii) distinguish genes subject to XCI from known escape genes, and (iv) explore, in a pilot set of donors aged 28 to 59 years, whether XCI patterns differ with age.

## 2 Methods

### 2.1 Datasets

Publicly available single-cell RNA sequencing (scRNA-seq) data of peripheral blood mononuclear cells (PBMCs) from four healthy female donors were obtained from the Gene Expression Omnibus (GEO). Three samples (GSM5227117, GSM5227141, and GSM5227148) were derived from Series GSE171555 [15], and one sample (GSM7061887) from Series GSE226039 [16]. Donors were aged 28, 40, 45, and 59 years (Table 2). All libraries were generated using the 10x Genomics Chromium v3.1.0 by alignment to GRCh38 platform using Cell Ranger [17]. I have selected the samples based on female sex, healthy donor status, availability of donor age, and availability of raw sequencing reads.

**Table 1:** Demographic characteristics of study subjects with GEO Accession.

| **Subject** | **Age (years)** | **Sex** | **Ethnicity** | **GEO Accession** |
|---|---|---|---|---|
| Healthy | 28 | Female | White, Non-Hispanic/Non-Latino | GSM5227117 |
| Healthy | 40 | Female | White, Non-Hispanic/Non-Latino | GSM5227141 |
| Healthy | 45 | Female | White, Non-Hispanic/Non-Latino | GSM5227148 |
| Healthy | 59 | Female | Not reported | GSM7061887 |

**Table 2:** Demographics and SNP Analysis of Study Subjects.

| **Subject** | **Age (years)** | **Sex** | **Ethnicity** | **GEO Accession** | **Informative X-linked Phased SNPs** | **Total Het SNPs** |
|---|---|---|---|---|---|---|
| Healthy | 28 | Female | White | GSM5227117 | 481 | 1387 |
| Healthy | 40 | Female | White | GSM5227141 | 381 | 1055 |
| Healthy | 45 | Female | White | GSM5227148 | 486 | 1321 |
| Healthy | 59 | Female | Not reported | GSM7061887 | 73 | 182 |

To extend the age range, PBMC scRNA-seq data from an additional 53-year-old female donor sampled during COVID-19 (GSM4697613; series GSE171555 [15]) were analyzed using the same workflow. Because of active infection, this donor was not included in the main analysis of healthy donors and is presented separately (Supplementary Note S1).

### 2.2 X-chromosome Inactivation Analysis Pipeline

A computational pipeline was implemented to investigate haplotype-specific gene expression and identify potential X-chromosome inactivation (XCI) escape genes using single-cell RNA sequencing data. The workflow consisted of sequencing data acquisition, read alignment, variant identification, heterozygous SNP selection, haplotype phasing and allele-specific expression analysis (Figure 1).

**Figure 1:**
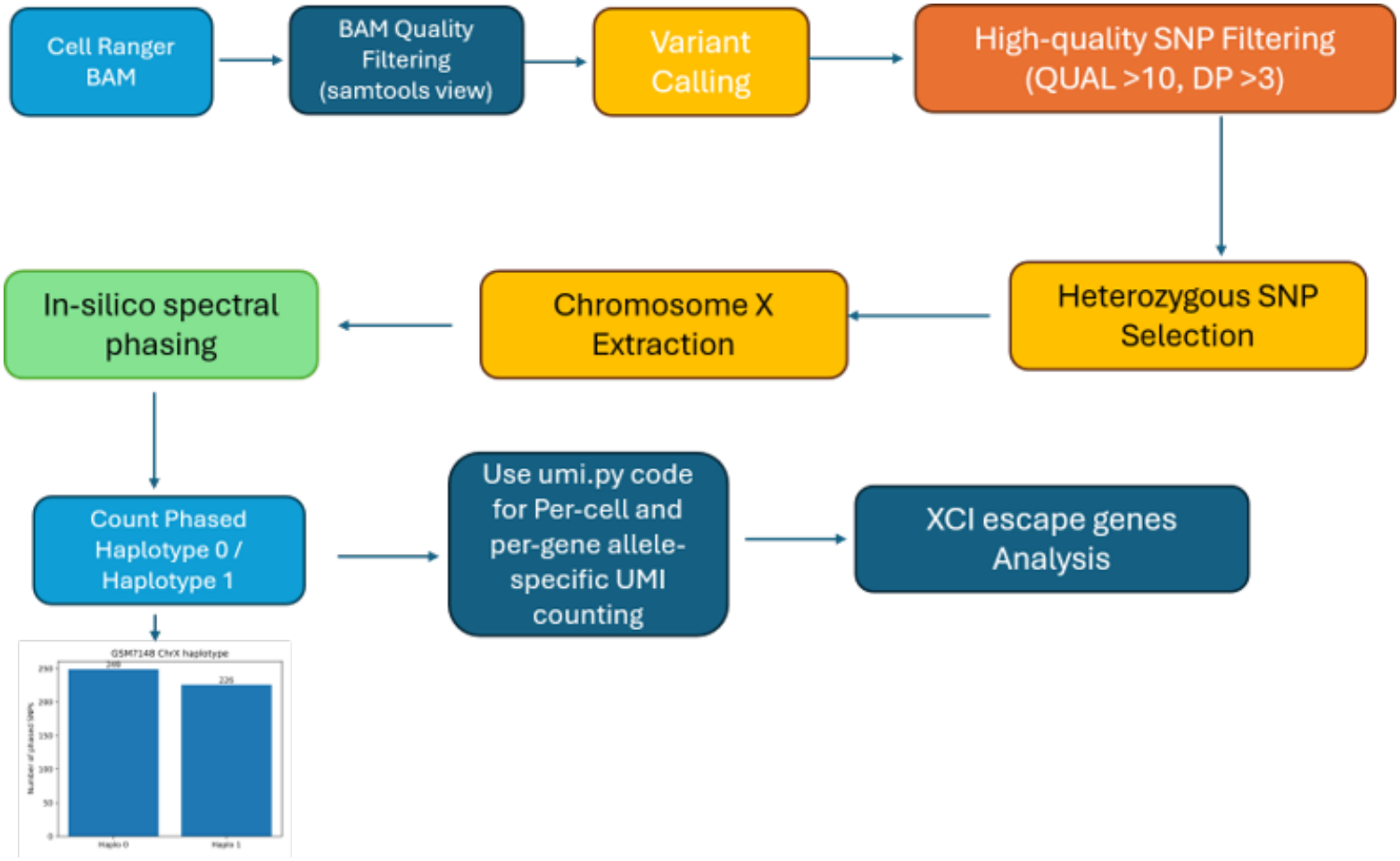
Bioinformatics workflow for X-chromosome inactivation analysis. Raw single-cell RNA sequencing data are processed into FASTQ files, followed by genome alignment and BAM generation. Variant calling and heterozygous SNP filtering are performed to identify informative chromosome X variants. Haplotype phasing and UMI-based allele-specific expression analysis are subsequently used to investigate gene-level expression patterns and identify potential XCI escape genes.

#### 2.2.1 Sequencing data acquisition and read processing

Raw sequencing data were obtained from the NCBI Sequence Read Archive (SRA) using the SRA Toolkit. FASTQ files were generated with `fastq-dump` using the `--split-files` and `--gzip` options, yielding three files per run containing the sample index, the cell barcode and unique molecular identifier (UMI), and the cDNA reads, respectively. Files were renamed to the Illumina naming convention required by Cell Ranger.

#### 2.2.2 Read alignment and BAM file generation

Reads were aligned to the human reference genome GRCh38 (10x Genomics `refdata-cellranger-GRCh38-3.0.0`) using Cell Ranger (`cellranger count`), which performs alignment, cell barcode and UMI correction, and gene quantification. The resulting BAM files, containing cell barcode (CB) and UMI (UB) tags, and the filtered gene-by-cell count matrices were used for downstream analyses.

#### 2.2.3 BAM file processing and SNP identification

Unmapped reads were removed, and BAM files were sorted and indexed using SAMtools [14]. The presence of CB and UB tags was verified for each sample. Variants were called using BCFtools `mpileup` (base alignment quality disabled; maximum per-file depth 10,000) followed by `bcftools call` using the multiallelic caller, reporting variant sites only. Variants with quality score >10 and read depth > 3 were retained, heterozygous genotypes were selected, and variants located on chromosome X were extracted for haplotype analysis.

#### 2.2.4 Haplotype phasing

Heterozygous chromosome X SNPs were phased using a cell-aware in-silico phasing approach that exploits XCI. Because each cell expresses X-linked alleles predominantly from a single active X chromosome, alleles from SNPs on the same parental X are expected to be co-detected in the same cells. For each pair of SNPs, allele calls (minimum 1 UMI per call) were compared across cells in which both SNPs were detected; SNP pairs observed jointly in at least 3 cells with consistent allele co-occurrence in *≥*70% of these cells were assigned to the same haplotype. This produced a phased VCF assigning each informative SNP allele to haplotype 0 (hap0) or haplotype 1 (hap1). A similar cell-based strategy has been described in FemXpress [13].

#### 2.2.5 Allele-specific expression analysis

For each read overlapping a phased SNP, the cell barcode, UMI, gene, and haplotype of the observed allele were recorded. Duplicate UMIs were collapsed so that each cell–UMI–gene combination was counted once, and haplotype-assigned UMIs were aggregated per cell, per gene, and per cell type after matching cell barcodes to quality-controlled, annotated cells. Allelic balance was expressed as the hap1 fraction, hap1/(hap0 + hap1), and only cell type–gene combinations with *≥*10 haplotype-assigned UMIs were reported.

#### 2.2.6 Identification of Potential XCI Escape Genes

Finally, gene-level XCI escape analysis was performed using a python script. The analysis integrated the original BAM file, phased chromosome X VCF file and gene annotation information in GTF format. SNP-containing reads were assigned to their corresponding genes and haplotypes to evaluate allele-specific expression patterns. Genes showing evidence of expression from both X-chromosome haplotypes were considered potential candidates for XCI escape.

#### 2.2.7 Single-cell preprocessing and quality control

Filtered gene-by-cell count matrices generated by Cell Ranger were analyzed separately for each donor in R using Seurat [18]. Cells with fewer than 200 or more than 6,000 detected genes, or with more than 20% of counts from mitochondrial genes, were removed. Counts were log-normalized, the 2,000 most variable genes were identified using the variance-stabilizing transformation method, and data were scaled prior to principal component analysis (PCA). A shared nearest-neighbor graph was constructed from the first 20 principal components, and cells were clustered using the Louvain algorithm at a resolution of 0.5. Uniform manifold approximation and projection (UMAP) was computed on the same 20 components for visualization.

Putative doublets were identified with DoubletFinder [19] using 20 principal components, pN = 0.25, pK = 0.09, and an expected doublet rate of 4-7.5%; only cells classified as singlets were retained.

#### 2.2.8 Cell-type annotation

Cell types were annotated at the single-cell level using SingleR [20] with the Human Primary Cell Atlas as reference (main labels). Labels were grouped into T cells, NK cells, monocytes, B cells, hematopoietic stem and progenitor cells (HSPCs), and other cells (including platelets and erythroid cells). Annotations were cross-checked against unsupervised clusters and cluster marker genes identified with the Wilcoxon rank-sum test (genes expressed in *≥* 25% of cells in the cluster, log_2_ fold change *≥* 0.25). Haplotype-assigned UMIs were subsequently restricted to cells passing all quality-control steps.

Overall, this workflow provides a computational approach for investigating chromosome X haplotype-specific expression and identifying candidate genes that may escape X-chromosome inactivation. I applied the haplotype-resolved workflow to PBMC scRNA-seq data from four healthy female donors aged 28, 40, and 45 years and 59 years female donors (Table 2).

## 3 Results

### 3.1 Identification and phasing of heterozygous chromosome X variants

Between 182 and 1,387 heterozygous chromosome X SNPs were identified per donor, of which 73–486 were phased and informative for haplotype assignment (Table 3). Across donors, 35–40% of heterozygous SNPs were phased; the remaining SNPs could not be assigned to a haplotype because they were not co-detected in a sufficient number of cells, as expected for sparse scRNA-seq data. The number of haplotype-assigned UMIs varied substantially between donors, from 17,519–21,513 in the 28- and 45-year-old donors to 593 in the 59-year-old donor, reflecting differences in sequencing depth.

**Table 3:** Chromosome X variant and haplotype summary per donor.

| **Donor** | **Age (y)** | **Het.<br>X SNPs** | **Phased<br>X SNPs** | **Major<br>haplotype (%)** |
|---|---|---|---|---|
| Healthy | 28 | 1,387 | 481 | 52.5 |
| Healthy | 40 | 1,055 | 381 | 51.9 |
| Healthy | 45 | 1,321 | 486 | 52.6 |
| Healthy | 59 | 182 | 73 | 58.7 |
| COVID-19<sup>*a*</sup> | 53 | 2,199 | 1,091 | 59.9 |

<sup>*a*</sup>Analyzed separately; see Supplementary Note S1.

### 3.2 Cell-type composition of PBMC samples

After quality control and doublet removal, cells from each donor were annotated into major immune cell types using SingleR (Figure 2). All four samples showed the expected composition of human PBMCs, with T cells as the most abundant population, followed by NK cells and monocytes, and smaller fractions of B cells and other cell types . In the 45-year-old donor, for example, T cells accounted for 65.3% of cells, NK cells for 15.8%, monocytes for 13.8%, and B cells for 3.7%. These annotations were used for all subsequent cell-type-level haplotype analyses.

**Figure 2:**
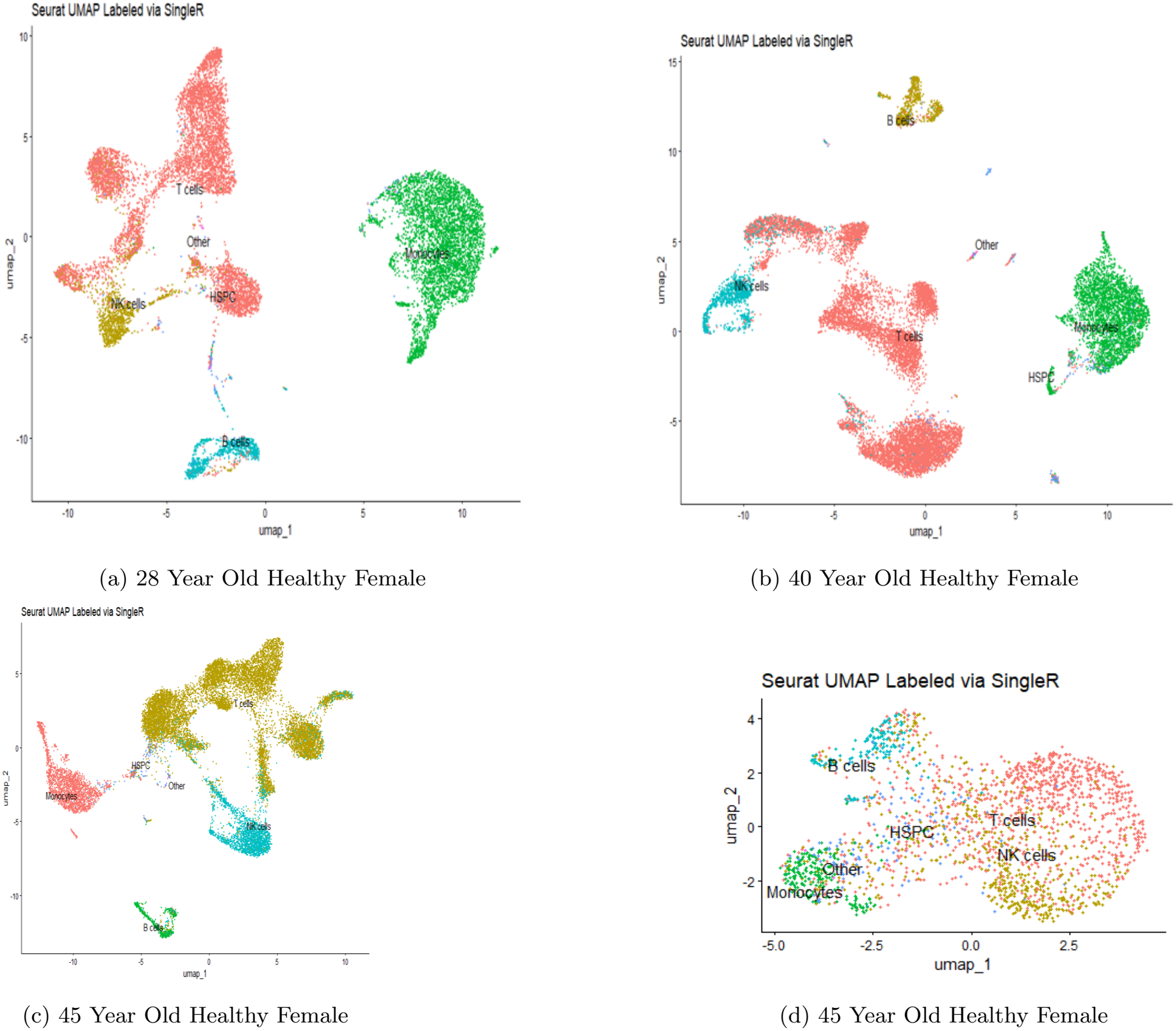
Broad immune cell type annotation across age groups on UMAP. Four-panel Uniform Manifold Approximation and Projection (UMAP) comparison of single-cell profiles across four age healthy female (A) 28 years, (B) 40 years, (C) 45 years, and (D) 59 years.

### 3.3 Overall X-linked haplotype balance per donor

I first quantified overall haplotype representation by summing all haplotype-assigned UMIs across chromosome X genes and cells in each donor (Figure 3; Table 3). Because haplotype labels are arbitrary between donors, imbalance was summarized as the fraction of UMIs derived from the more highly expressed (major) haplotype. All three healthy donors showed near-balanced expression with a slight bias toward one haplotype: the major haplotype accounted for 52.5% of UMIs in the 28-year-old donor (11,301 of 21,513), [51.9]% in the 40-year-old donor ([1,470] of [2,830]), and 52.6% in the 45-year-old donor (9,223 of 17,519). The 59-year-old donor showed a higher major haplotype fraction of 58.7%. These modest donor-level imbalances, comparable across donors aged 28 to 59 years, indicate that X-linked expression in PBMCs remains close to balanced in early to mid adulthood. Because age-related XCI skewing in blood is reported to become more pronounced mainly in older individuals [6, 21], the absence of a clear age pattern in this age range is not unexpected, and older donors will be needed to assess age-associated changes. Gene-level haplotype counts for all informative X-linked genes in each donor are shown in Appendix.

**Figure 3:**
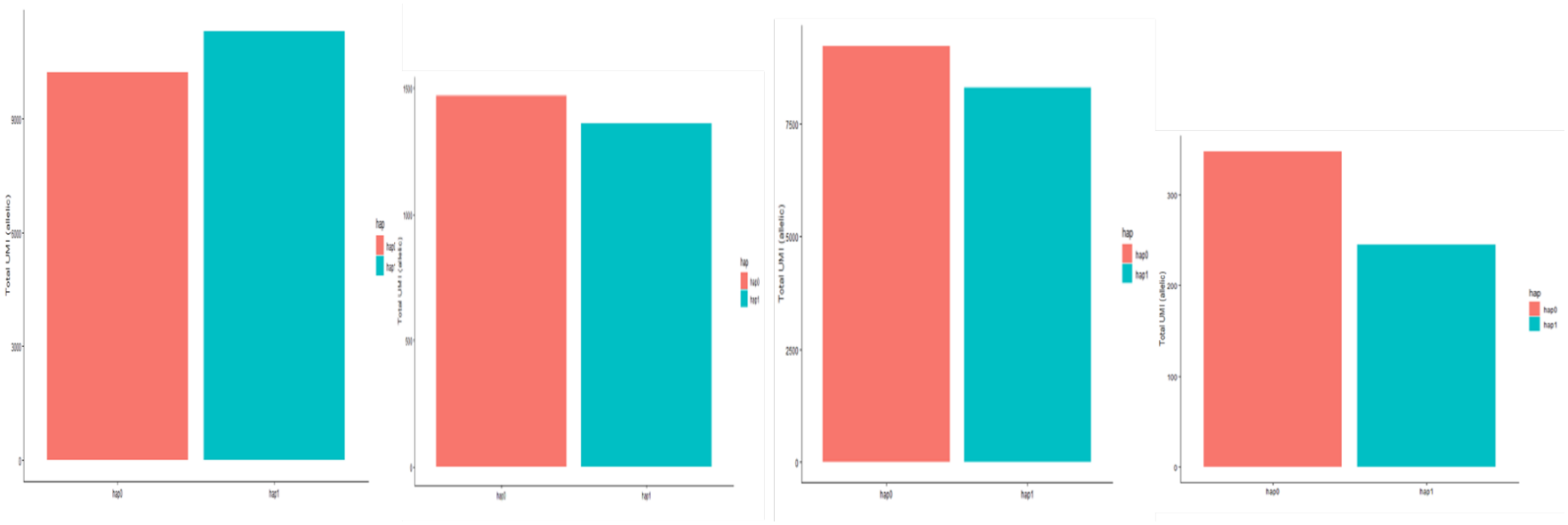
Total UMI (allelic) Comparison across Ages (28, 40, 45, and 59 years)

### 3.4 XCI escape genes show balanced biallelic expression

To assess the accuracy of haplotype assignment, I examined genes in the pseudoautosomal region 1 (PAR1), which escape XCI and are expected to be expressed from both X chromosomes. In contrast to XCI-subject genes, *CD99* showed balanced expression from both haplotypes in all major cell types and donors, with hap1 fractions of approximately 0.45–0.60 in T cells, NK cells, monocytes, and B cells in the 28-, 40-, and 45-year-old donors (Figure 4a). *IL3RA* showed hap1 fractions of approximately [0.45–0.60] in T cells and monocytes (Figure 4b), and *P2RY8* showed hap1 fractions of approximately [0.30–0.55] across cell types (Figure 4c), indicating predominantly biallelic expression with greater variability, likely due to lower UMI counts. A moderate deviation from balanced expression in NK cells (hap1 fraction 0.67, suggesting possible cell-type-specific variation in escape of P2RY8, which will require confirmation in additional donors.

**Figure 4:**
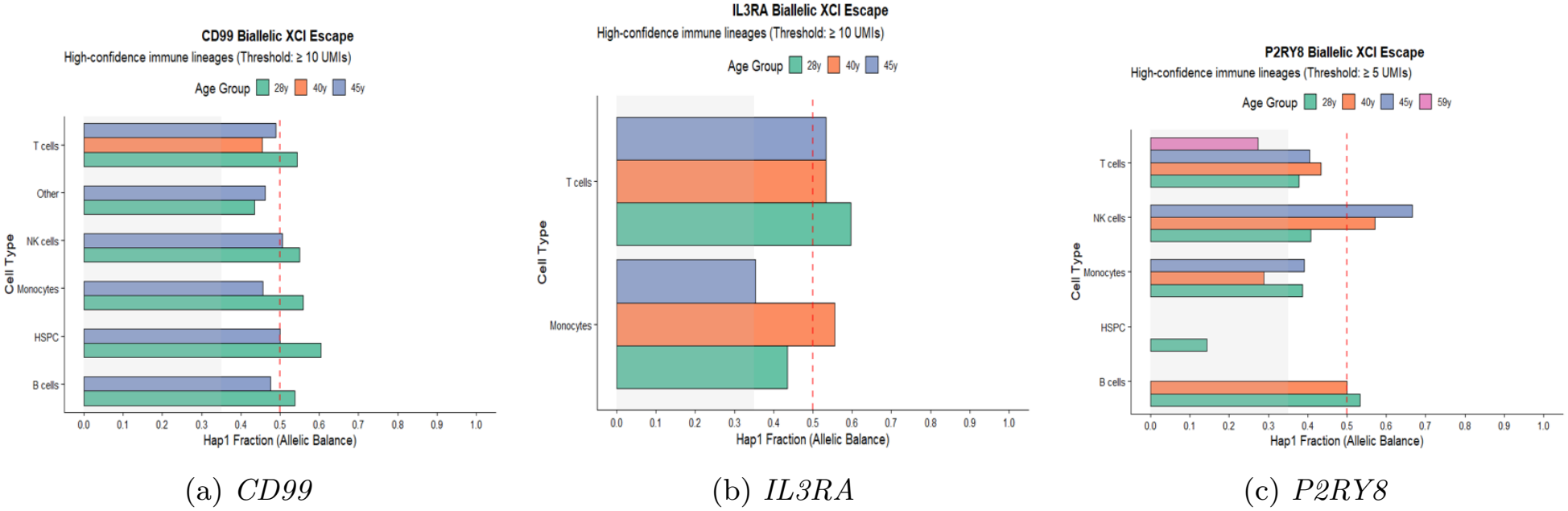
Hap1 fraction of the PAR1 escape genes (a) *CD99*, (b) *IL3RA*, and (c) *P2RY8* across immune cell types and donors. The dashed line marks balanced (0.5) expression.

The balanced expression of escape genes, contrasting with the consistent monoallelic bias of XCI-subject genes such as *PRRG3*, supports the reliability of the haplotype assignment. Not all X-linked genes showed clear monoallelic or biallelic patterns. *FTX*, a long non-coding RNA located in the X-inactivation centre, showed hap1 fractions of 0.40–0.53 in T cells and monocytes, with more variable values in less abundant cell types (Figure 5). This pattern was consistent with predominantly biallelic or variable expression rather than stable monoallelic silencing [22].

**Figure 5:**
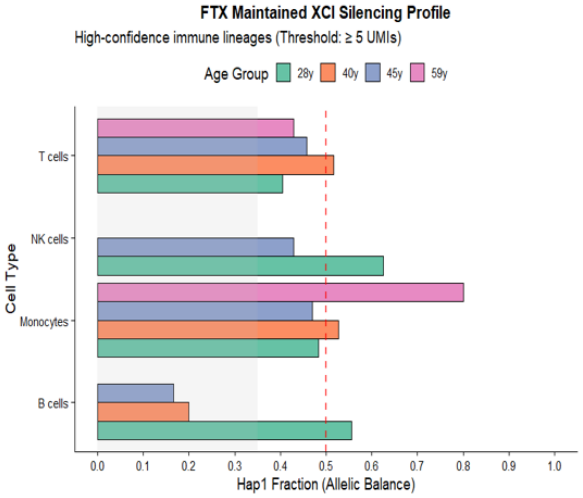
Hap1 fraction of *FTX* across immune cell types and donors. *FTX* is a long non-coding RNA located in the X-inactivation centre. The dashed line marks balanced (0.5) expression. Only cell types with *≥*5 haplotype-assigned UMIs are shown.

### 3.5 Haplotype bias of XCI-subject genes is shared across immune cell types

*PRRG3*, a gene subject to XCI, showed a strong and consistent haplotype bias across immune cell types within each donor (Figure 6). In the 28-year-old donor, the hap1 fraction was 0.29 in T cells (210 UMIs), 0.22 in monocytes (139 UMIs), and 0.29 in B cells (17 UMIs); in the 40-year-old donor, it was 0.25 in T cells (128 UMIs), 0.17 in monocytes (158 UMIs), 0.27 in NK cells (15 UMIs), and 0.31 in B cells (29 UMIs). A similar pattern was observed in the 45-year-old donor. This consistent bias across lineages within each donor indicates that allelic imbalance of *PRRG3* is shared across the PBMC compartment rather than restricted to a single cell type. The 59-year-old donor could not be evaluated because of insufficient haplotype-assigned UMIs. Figure 7 shows the haplotype-specific expression of PRRG3 across immune cell types of 3 donors.

**Figure 6:**
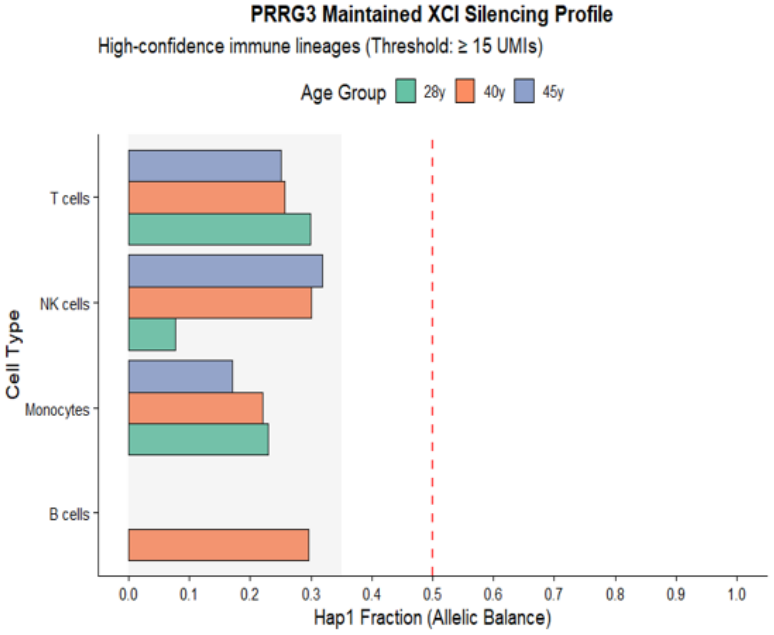
Hap1 fraction of *PRRG3* across immune cell types and donors. *PRRG3* is a long non-coding RNA located in the X-inactivation centre. The dashed line marks balanced (0.5) expression. Only cell types with *≥*15 haplotype-assigned UMIs are shown.

**Figure 7:**
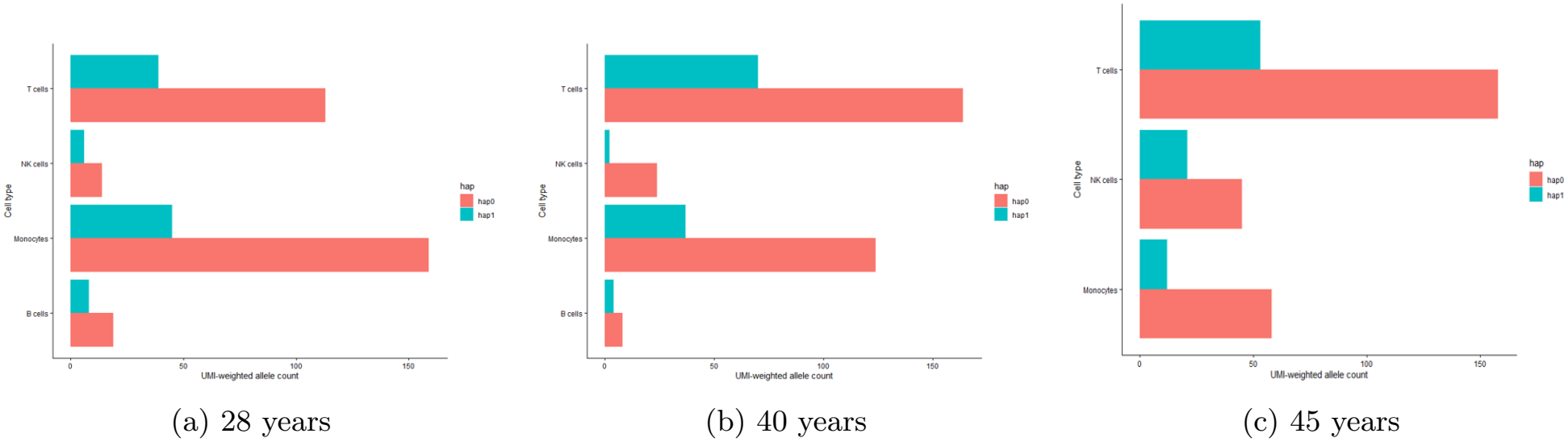
Haplotype-specific expression of *PRRG3* across immune cell types in donors aged (A) 28, (B) 40, and (C) 45 years. Bars show the number of haplotype-assigned UMIs derived from hap0 and hap1 in each cell type. In all donors, *PRRG3* was expressed predominantly from one haplotype in T cells, NK cells, monocytes, and B cells. The 59-year-old donor was not shown because of insufficient haplotype-assigned UMIs.

## 4 Conclusions

In this study, we applied a read-based haplotype-resolved workflow to scRNA-seq data from female PBMCs and showed that X-chromosome inactivation patterns can be recovered directly from standard droplet-based sequencing data, without parental genotypes. The most consistent finding was that XCI-subject genes, most clearly *PRRG3*, were expressed predominantly from the same haplotype in T cells, NK cells, monocytes, and B cells within each donor. Because these lineages diverge early in hematopoiesis, a shared bias suggests that XCI skewing in peripheral blood is established at the level of hematopoietic stem or progenitor cells, rather than arising independently within individual cell types. This interpretation is consistent with previous studies showing that skewed XCI in blood reflects the clonal composition of the hematopoietic stem cell pool.

In contrast to the clear bias observed for individual genes, overall donor-level haplotype representation was close to balanced (52–53% for the major haplotype). This difference is largely methodological: haplotype labels are assigned independently within each phase block, so aggregating counts across genes located in different blocks combines biases of opposite labels and dilutes the signal, and escape genes contribute balanced expression. Gene-level and cell-type-level measures are therefore more informative indicators of XCI skewing than donor-level totals in scRNA-seq data. Our findings complement recent tools such as FemXpress [13], which assign cells to their inactive-X origin using expressed SNPs; here I focused specifically on how haplotype bias is distributed across immune lineages in healthy PBMCs.

Genes in the pseudoautosomal region, which escape XCI, provided an internal control for haplotype assignment. *CD99* showed balanced expression across all cell types and donors, and *P2RY8* showed predominantly balanced but more variable expression, consistent with its lower expression level. The clear contrast between monoallelic expression of XCI-subject genes and biallelic expression of escape genes supports the reliability of the approach. Not all genes fit clearly into either category; the long non-coding RNA *FTX* showed largely balanced but variable expression, in line with reports that XCI status can vary between genes, cell types, and individuals.

This study has several limitations. First, the number of donors was small, with one donor per age, so differences between individuals cannot be attributed to age; larger cohorts will be needed to test age-associated changes in XCI skewing, which have been reported in bulk studies. Second, read-backed phasing from short-read scRNA-seq data linked only about one-third of heterozygous SNPs, and phasing was limited to local blocks, preventing chromosome-wide haplotype assignment. Third, low expression of many X-linked genes, particularly in less abundant cell types, resulted in few haplotype-assigned UMIs and unstable estimates; I therefore restricted analyses to cell type–gene combinations with *≥*10 UMIs. Fourth, one donor (59 years) had substantially lower sequencing depth and came from a different dataset, preventing gene-level analysis for this sample. Finally, cell-type annotation relied on reference-based classification, which may misassign rare populations.

In conclusion, haplotype-resolved analysis of scRNA-seq data enables cell-type-resolved characterization of XCI in human PBMCs. The shared haplotype bias across immune lineages observed here supports a stem-cell origin of XCI skewing in blood and provides a framework for larger studies examining how XCI patterns change with age and in immune-mediated disease.

## Supplementary Results

### Gene-level haplotype representation

Supplementary Figure 8 shows haplotype-assigned UMI counts for all X-linked genes with *≥* 10 UMIs in each donor. The number of informative genes varied between donors, reflecting differences in sequencing depth and heterozygosity. Genes subject to XCI, such as *PRRG3*, showed predominantly monoallelic expression, whereas PAR1 genes, including *CD99* and *P2RY8*, showed balanced expression from both haplotypes. In the 59-year-old donor, few genes reached the UMI threshold, consistent with its low sequencing depth.

**Figure 8:**
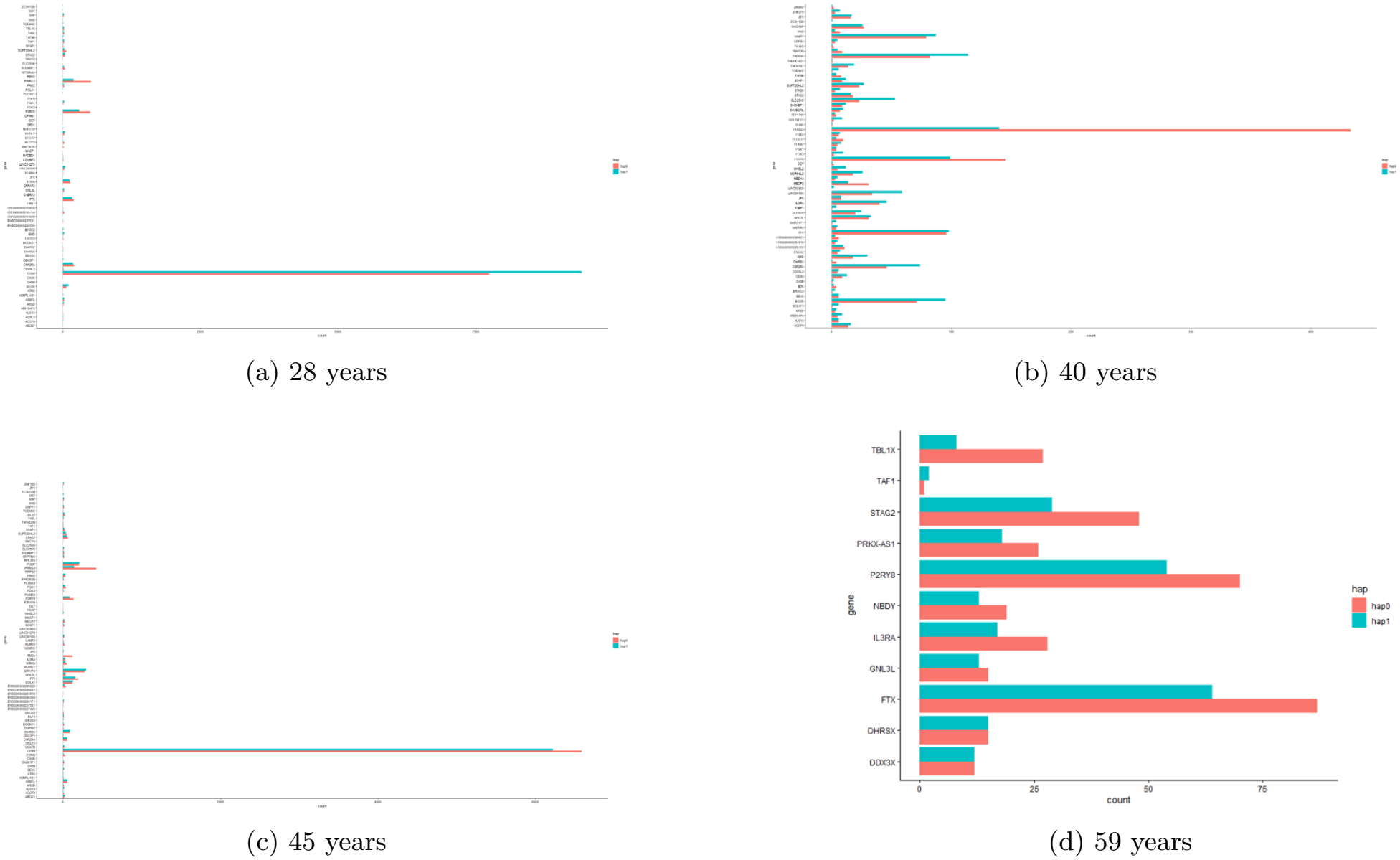
Gene-level haplotype representation of X-linked genes in each donor. Bars show the number of haplotype-assigned UMIs derived from hap0 and hap1 for each gene, summed across all cells. Genes subject to XCI (e.g., *PRRG3* ) show predominantly monoallelic expression, whereas PAR1 escape genes (e.g., *CD99, P2RY8* ) show balanced expression from both haplotypes. Only genes with *≥*10 haplotype-assigned UMIs are shown. Haplotype labels are assigned independently within each phase block and are not comparable between genes or donors.

## Supplementary Note S1: Extending the age range

To extend the age range of the analysis, I additionally analyzed PBMC scRNA-seq data from a 53-year-old White female donor (GSM4697613). This donor had COVID-19 at the time of sampling and was therefore not included in the main analysis of healthy donors. Data were processed using the same quality-control, annotation, and haplotype-assignment workflow.

In this donor, 2,199 heterozygous chromosome X SNPs were identified, of which 1,091 (49.6%) were phased. At the donor level, the major haplotype accounted for 59.9% of haplotype-assigned UMIs (2,474 of 4,128; Supplementary Figure 10a–b), higher than in the healthy donors aged 28–45 years (52–53%) and similar to the 59-year-old healthy donor (58.7%). *PRRG3* showed a consistent haplotype bias across cell types, (Supplementary Figure 10d), whereas the escape gene *CD99* remained close to balanced expression in most cell types (hap1 fraction 0.54–0.57 in monocytes, NK cells, and T cells; Supplementary Figure 10c).

**Figure 9:**
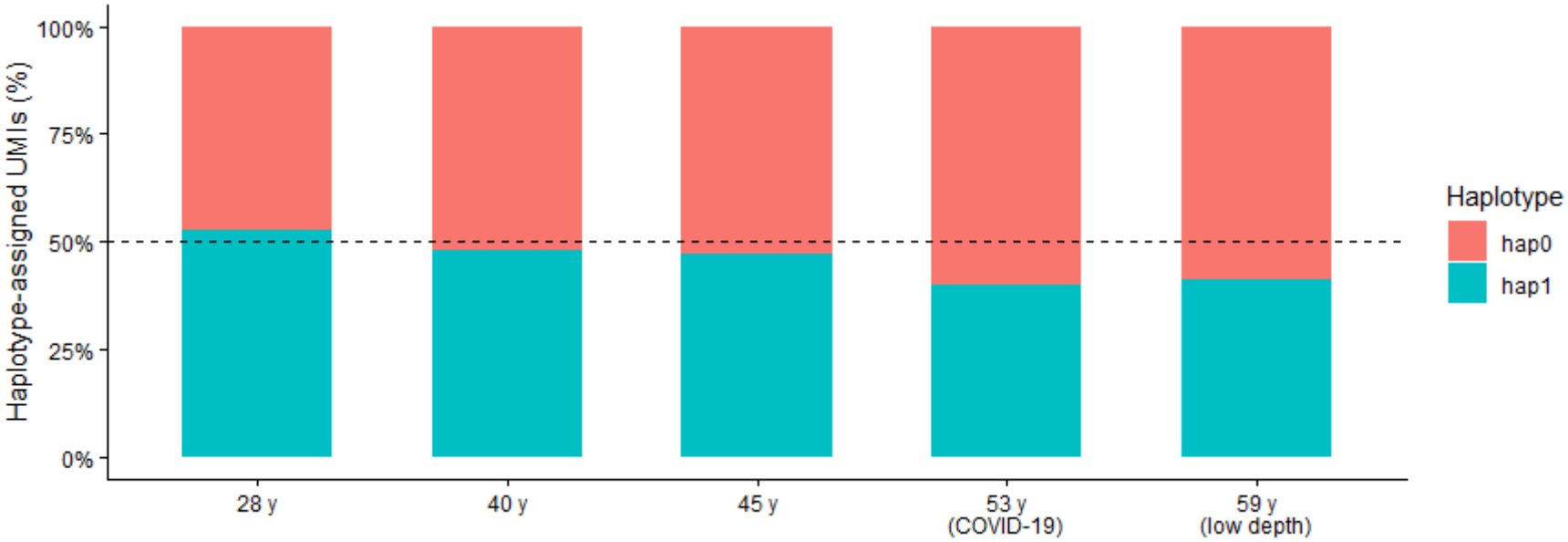
Haplotype Summary of all donors. Dashed lines mark balanced (0.5) expression.

**Figure 10:**
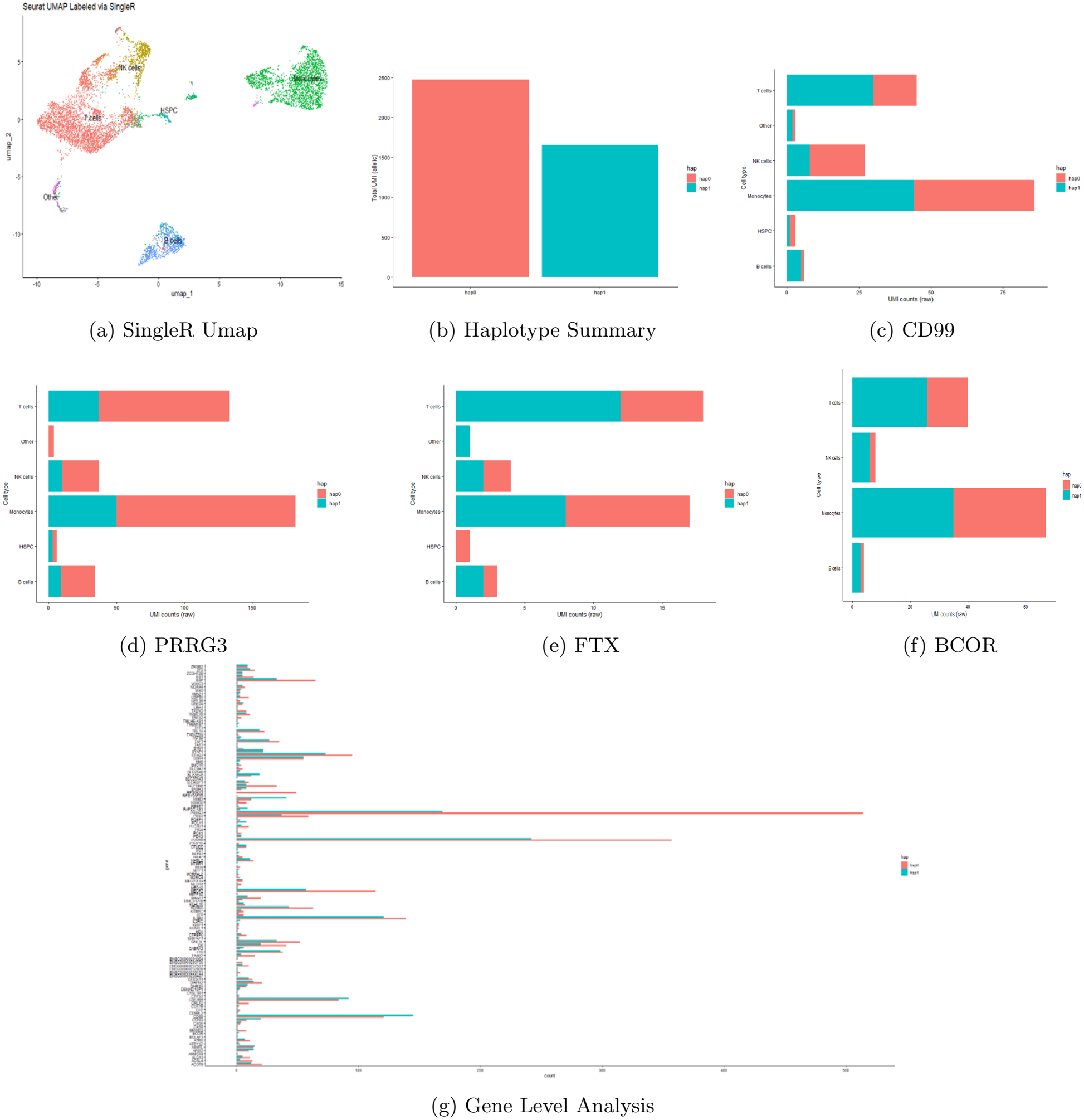
Haplotype-resolved analysis of a 53-year-old female donor with COVID-19. (a) SingleR celltype annotation. (b) Total haplotype-assigned UMIs from hap0 and hap1. (c) Hap1 fraction of the PAR1 escape gene *CD99*. (d) *PRRG3*. (e) *FTX*. (f) *BCOR*. (g) Gene-level haplotype counts.

*FTX* and *BCOR* showed in (Supplementary Figure 10 e-f). Gene-level haplotype counts are shown in Supplementary Figure 10g.

Together, the two donors older than 50 years showed higher donor-level haplotype imbalance than the three younger donors, consistent with reports that XCI skewing in blood increases with age [21, 12]. However, this observation should be interpreted with caution: the 53-year-old donor had active COVID-19, which alters immune cell composition, and the 59-year-old donor had substantially lower sequencing depth. Larger cohorts of healthy donors across a wider age range will be required to confirm age-associated changes (Figure 10).

## References

[1] Lyon Mf. Gene action in the x-chromosome of the mouse. Nature, 190:372–375, 1961.

[2] Laura Carrel and Huntington F Willard. X-inactivation profile reveals extensive variability in x-linked gene expression in females. Nature, 434(7031):400–404, 2005.

[3] Taru Tukiainen, Alexandra-Chloé Villani, Angela Yen, Manuel A Rivas, Jamie L Marshall, Rahul Satija, Matt Aguirre, Laura Gauthier, Mark Fleharty, Andrew Kirby, et al. Landscape of x chromosome inactivation across human tissues. Nature, 550(7675):244–248, 2017.

[4] Bradley P Balaton, Allison M Cotton, and Carolyn J Brown. Derivation of consensus inactivation status for x-linked genes from genome-wide studies. Biology of sex differences, 6(1):35, 2015.

[5] Lambert Busque, Robert Mio, Johanne Mattioli, Elise Brais, Normand Blais, Yves Lalonde, Marion Maragh, and D Gary Gilliland. Nonrandom x-inactivation patterns in normal females: lyonization ratios vary with age. 1996.

[6] Antonino Zito, Matthew N Davies, Pei-Chien Tsai, Susanna Roberts, Rosa Andres-Ejarque, Stefano Nardone, Jordana T Bell, Chloe CY Wong, and Kerrin S Small. Heritability of skewed x-inactivation in female twins is tissue-specific and associated with age. Nature communications, 10(1):5339, 2019.

[7] Siddhartha Jaiswal, Pierre Fontanillas, Jason Flannick, Alisa Manning, Peter V Grauman, Brenton GMar, R Coleman Lindsley, Craig H Mermel, Noel Burtt, Alejandro Chavez, et al. Age-related clonal hematopoiesis associated with adverse outcomes. New England Journal of Medicine, 371(26):2488–2498, 2014.

[8] Mélanie Souyris, Claire Cenac, Pascal Azar, Danièle Daviaud, Astrid Canivet, Solange Grunenwald, Catherine Pienkowski, Julie Chaumeil, José E Mejía, and Jean-Charles Guéry. Tlr7 escapes x chromosome inactivation in immune cells. Science immunology, 3(19):eaap8855, 2018.

[9] Jianle Wang, Camille M Syrett, Marianne C Kramer, Arindam Basu, Michael L Atchison, and Montserrat C Anguera. Unusual maintenance of x chromosome inactivation predisposes female lymphocytes for increased expression from the inactive x. Proceedings of the National Academy of Sciences, 113(14):E2029–E2038, 2016.

[10] Marco Garieri, Georgios Stamoulis, Xavier Blanc, Emilie Falconnet, Pascale Ribaux, Christelle Borel, Federico Santoni, and Stylianos E Antonarakis. Extensive cellular heterogeneity of x inactivation revealed by single-cell allele-specific expression in human fibroblasts. Proceedings of the National Academy of Sciences, 115(51):13015–13020, 2018.

[11] Grace XY Zheng, Jessica M Terry, Phillip Belgrader, Paul Ryvkin, Zachary W Bent, Ryan Wilson, Solongo B Ziraldo, Tobias D Wheeler, Geoff P McDermott, Junjie Zhu, et al. Massively parallel digital transcriptional profiling of single cells. Nature communications, 8(1):14049, 2017.

[12] Margaret Gadek, Cayce K Shaw, Samira Abdulai-Saiku, Rowan Saloner, Francesca Marino, Dan Wang, Luke W Bonham, Jennifer S Yokoyama, Barbara Panning, Bérénice A Benayoun, et al. Aging activates escape of the silent x chromosome in the female mouse hippocampus. Science Advances, 11(10):eads8169, 2025.

[13] Xin Wang, Yingke Ma, Fan Li, Wentao Cui, Tianshi Pan, Siqi Wang, Sinan Ma, Qingtong Shan, Chao Liu, Yukai Wang, et al. Femxpress: Systematic analysis of x chromosome inactivation heterogeneity in female single-cell rna-seq samples. Advanced Science, 12(35):e04754, 2025.

[14] Petr Danecek, James K Bonfield, Jennifer Liddle, John Marshall, Valeriu Ohan, Martin O Pollard, Andrew Whitwham, Thomas Keane, Shane A McCarthy, Robert M Davies, et al. Twelve years of samtools and bcftools. Gigascience, 10(2):giab008, 2021.

[15] Chen Yu, Sejiro Littleton, Nicholas S Giroux, Rose Mathew, Shengli Ding, Joan Kalnitsky, Yuchen Yang, Elizabeth Petzold, Hong A Chung, Grecia O Rivera, et al. Mucosal-associated invariant t cell responses differ by sex in covid-19. Med, 2(6):755–772, 2021.

[16] Han G Duong, Eunice J Choi, Paul Hsu, Natalie R Chiang, Shefali A Patel, Jocelyn G Olvera, Yi Chia Liu, Yun Hsuan Lin, Priscilla Yao, William H Wong, et al. Identification of cd8+ t-cell–immune cell communications in ileal crohn’s disease. Clinical and Translational Gastroenterology, 14(5):e00576, 2023.

[17] Grace XY Zheng, Jessica M Terry, Phillip Belgrader, Paul Ryvkin, Zachary W Bent, Ryan Wilson, Solongo B Ziraldo, Tobias D Wheeler, Geoff P McDermott, Junjie Zhu, et al. Massively parallel digital transcriptional profiling of single cells. Nature communications, 8(1):14049, 2017.

[18] Rahul Satija, Jeffrey A Farrell, David Gennert, Alexander F Schier, and Aviv Regev. Spatial reconstruction of single-cell gene expression data. Nature biotechnology, 33(5):495–502, 2015.

[19] Christopher S McGinnis, Lyndsay M Murrow, and Zev J Gartner. Doubletfinder: doublet detection in single-cell rna sequencing data using artificial nearest neighbors. Cell systems, 8(4):329–337, 2019.

[20] Dvir Aran, Agnieszka P Looney, Leqian Liu, Esther Wu, Valerie Fong, Austin Hsu, Suzanna Chak, Ram P Naikawadi, Paul J Wolters, Adam R Abate, et al. Reference-based analysis of lung single-cell sequencing reveals a transitional profibrotic macrophage. Nature immunology, 20(2):163–172, 2019.

[21] Jonas Mengel-From, Rune Lindahl-Jacobsen, Marianne Nygaard, Mette Soerensen, Karen Helene Ørstavik, Jens Michael Hertz, Karen Andersen-Ranberg, Qihua Tan, and Kaare Christensen. Skewness of x-chromosome inactivation increases with age and varies across birth cohorts in elderly danish women. Scientific reports, 11(1):4326, 2021.

[22] Corinne Chureau, Sophie Chantalat, Antonio Romito, Angélique Galvani, Laurent Duret, Philip Avner, and Claire Rougeulle. Ftx is a non-coding rna which affects xist expression and chromatin structure within the x-inactivation center region. Human molecular genetics, 20(4):705–718, 2011.

